# A silent start codon variant in *MT-CYB* abolishes mitochondrial RNA processing

**DOI:** 10.64898/2026.12.10.772840

**Authors:** Laura Ebner, René G. Feichtinger, Katja Steinbrücker, Dietmar Schiller, Willem E. Corver, Karin Brugger, Kathrin Zwifl, Dominik S. Westphal, Daniel Weghuber, Saskia B. Wortmann, Johannes A. Mayr

## Abstract

Human mitochondrial DNA (mtDNA) is transcribed into polycistronic transcripts that undergo processing to generate mature mRNAs. Non-canonical junctions, such as *MT-ND5-MT-CYB*, lack a flanking tRNA, and its underlying processing mechanisms are incompletely understood. A male adult presented with infantile-onset, non-progressive myopathy, elevated serum lactate, and complex III deficiency in muscle tissue. A novel mtDNA variant m.14749G>A, inducing a silent start codon change in *MT-CYB* from AUG to AUA, was detected at an amount of 90% in muscle (fibroblasts 26%, blood 3%). Nanopore direct long-read RNA sequencing revealed that the variant m.14749G>A prevents non-canonical processing between *MT-ND5* and *MT-CYB*. Correctly processed *MT-CYB* transcripts carried only the wild-type AUG start codon. High variant levels directly correlated with the extent of complex III impairment in patient-derived fibroblasts. The conserved position m.14749G within the *MT-CYB* start codon is therefore a critical sequence element for non-canonical processing of the *MT-ND5-MT-CYB* junction. This is the first report of a single nucleotide start codon variant in the mtDNA that results in a mitochondrial RNA processing defect and causes human mitochondrial disease.

**SYNOPSIS IMAGE:** 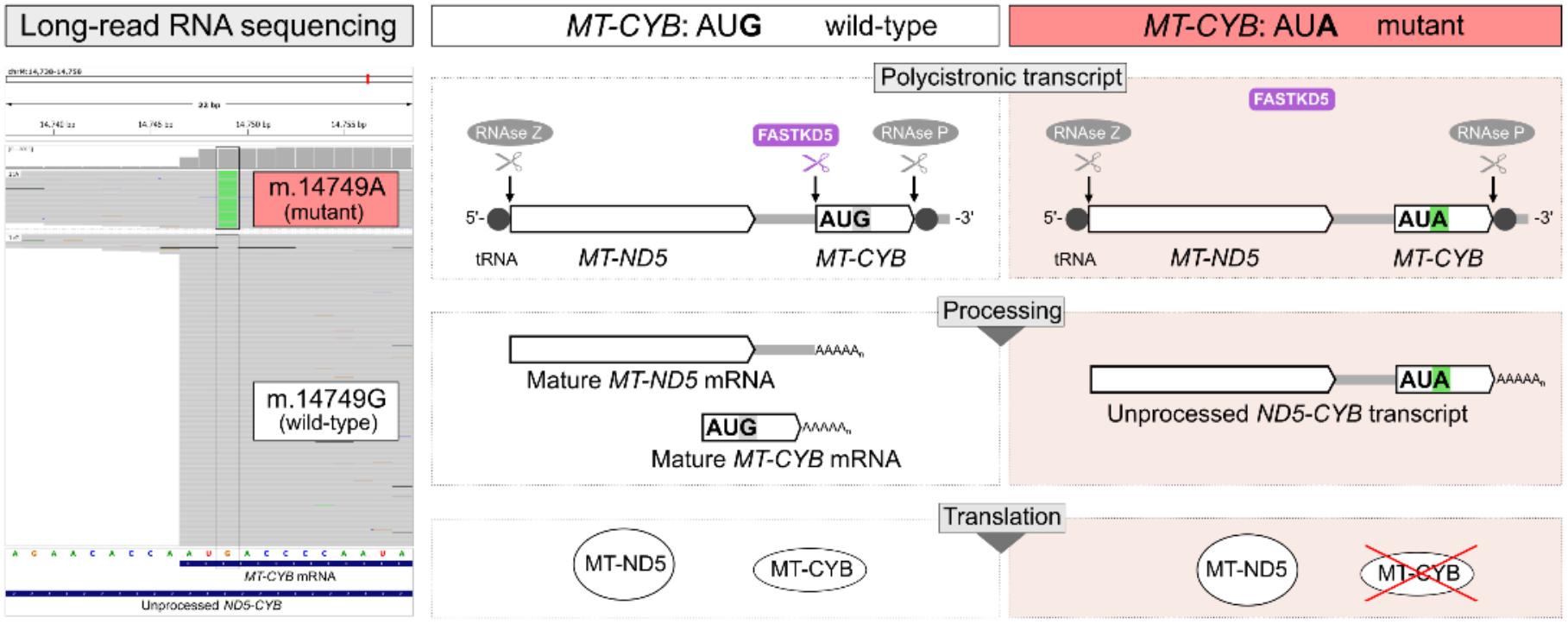

## INTRODUCTION

The human mitochondrial genome (mtDNA) is a small, 16,569 bp long, circular DNA molecule which encodes 13 proteins, 22 tRNAs and 2 rRNAs and contains no introns. To form mature mitochondrial RNAs, the mtDNA is first transcribed into long and continuous, polycistronic transcripts (mtRNA) by the mitochondrial RNA polymerase (POLRMT) from either the heavy (H) or light (L) strand (1,2). These polycistronic transcripts then undergo endonucleolytic cleavage and maturation steps to form 11 messenger RNAs, of which two are bicistronic, 22 tRNAs and 2 rRNAs.

The majority of the mitochondrial RNAs are encoded on the heavy strand; only MT-ND6 and 8 tRNAs are encoded on the light strand (3). Most of the 11 mitochondrial mRNAs and the two rRNAs are flanked by tRNAs. The tRNAs guide the cleavage of the polycistronic transcripts at the canonical cleavage junctions, known as the “tRNA punctuation model” (4). tRNAs are recognised and cleaved by mtRNase P (TRMT10C, PRORP, HSD17B10) on the 5’-end and by mtRNase Z (ELAC2) on the 3’-end, which subsequently releases the mature mRNAs (4,5). However, the gene junctions between *MT-ND5* and *MT-CYB*, between *MT-ATP8/ATP6* and *MT-CO3*, the 5’-end of *MT-CO1* and the 3’-end of *MT-ND6* are not flanked by tRNAs. Hence, other mechanisms and factors are required for processing and maturation (6–8).

In recent years, members of the Fas-activated serine/threonine kinase (FASTK) family of proteins have been shown to play important roles in non-canonical processing and mtRNA regulation and stability (9,10). Of the six members in total, FASTKD5 is critical for the cleavage of the three non-canonical junctions on the heavy strand. Silencing or knockout of FASTKD5 led to an accumulation of unprocessed *MT-ND5-MT-CYB*, *MT-ATP8/ATP6-MT-CO3* and *5’-*unprocessed *MT-CO1* transcripts, while processing of the light-strand non-canonical junction, the 3’-end of *MT-ND6,* was not impaired (11–13). A recent study employing an in vitro cleavage assay confirmed that FASTKD5 cleaves the non-canonical junctions between *MT-ND5* and *MT-CYB*, *MT-ATP8/ATP6* and *MT-CO3,* and the 5’-end of *MT-CO1* (13). Knockout of FASTKD4 led to reduced cleavage of the *MT-ND5-MT-CYB* junction, suggesting it plays a role in processing of this junction, though no nuclease activity was identified for FASTKD4 (12,14–16).

It is unknown how the non-canonical cleavage sites are recognised by FASTKD5, as there are no clear sequence motifs or structures which indicate the non-canonical processing sites (6,13). In human mitochondria, *MT-CYB*, *MT-CO1* and *MT-CO3* use AUG as the start codon (3). For *MT-CYB,* AUG is highly conserved in vertebrates. Similarly, *MT-CO3* and *MT-CO1* show conservation of the AUG start codon, although conservation is less strict for *MT-CO1*. The genetic code of mitochondria differs slightly from the nuclear genetic code. For example, in mitochondria, AUG, AUA and AUU are recognised as start codons (3). Recent studies showed that the nature of the *MT-CYB* and *MT-CO1* start codon impacted non-canonical processing efficiency and specificity. A change of the AUG start codon to AUA in an in vitro cleavage assay reduced cleavage efficiency of the two non-canonical cleavage sites, coupled with the formation of unspecific cleavage products. This provided the first evidence that the identity of the start codon might be relevant for non-canonical processing (13).

A unique feature of mtDNA is its variable number of copies per cell, which directly correlates with their energy demand. Another peculiarity of mtDNA is the gradually variable degree of genetic variants, which is called heteroplasmy. Typically, for a pathogenic mtDNA variant, a certain threshold in the degree of heteroplasmy has to be reached in order to observe functional decline in the affected cells (17). Since 1988, numerous variants in the mtDNA and in all mitochondrial genes have been reported to cause human disease (18,19), with defects in mitochondrial RNA metabolism being one of many mechanisms involved (20). Variants in nuclear-encoded mitochondrial genes as well as mtDNA variants have been described to cause mitochondrial RNA processing defects (20–25). mtDNA variants located within the coding region of mitochondrial mRNAs have not been associated with mitochondrial RNA processing defects in humans so far.

Here we report an adult male with infantile-onset exercise intolerance and elevated serum lactate. We identified a novel silent variant in the start codon of *MT-CYB* with varying degrees of heteroplasmy and complex III deficiency in different tissues. We hypothesise that this mtDNA variant interferes with non-canonical processing between *MT-ND5* and *MT-CYB*. To investigate this, we performed a detailed analysis of the mitochondrial transcripts using long-read RNA sequencing.

## MATERIALS AND METHODS

### Ethics

The patient gave written informed consent for genetic investigations and inclusion into this study. All studies performed followed the declaration of Helsinki (2024) (26) and were approved by the ethics committee Salzburg (415-E/2552/10-2019).

### Exome sequencing

Trio exome sequencing was performed from DNA isolated from EDTA blood. Amplification of coding exons, including adjacent intron regions (+/-20), was performed with Agilent SureSelect Clinical Research Exome V4 (CRE V4) + Mitochondrial Genome (Santa Clara, U.S.A.) from genomic DNA, followed by high-throughput sequencing. Raw data was generated on the NovaSeq 6000 (Illumina, San Diego, U.S.A.) reaching a 30-fold coverage of at least 96% of target regions. Alignment of the sequences against the human reference genome GRCh37 (hg19) and data analysis was done with Varsome Clinical (Saphetor, Lausanne, Switzerland). Variants were classified according to the American College of Medical Genetics and Genomics (ACMG) guidelines (27,28).

### Fibroblast cell culture

Fibroblasts were cultured from a skin biopsy of the patient. Culture conditions were 37 °C and 5% CO2 in Dulbecco’s Modified Eagle’s Medium (DMEM) high glucose supplemented with 0.1 mM pyruvate, 10% fetal bovine serum (FBS), penicillin (100 U/ml), streptomycin (100 µg/ml) and amphotericin B (0.25 µg/ml). For DNA and RNA isolation cells were cultured to 80% confluency in T175 flasks. Cells were isolated for further analysis by detaching with 10 ml 0.05% trypsin/0.53 mM EDTA for 3 min at 37°C and 5% CO2.

### Investigation of mitochondrial energy metabolism

The analysis of the aerobic metabolism in 600 x g supernatant of a native, unfrozen muscle biopsy included investigation of radiolabelled substrate oxidation (29) and spectrophotometric analysis respiratory chain complexes I-IV, ATP synthase, and citrate synthase (30).

### Immunohistochemical staining

Formalin-fixed, paraffin-embedded (FFPE) muscle tissue sections were deparaffinized in xylene and rehydrated through graded isopropanol to distilled water. Antigen retrieval was performed in antigen retrieval buffer at 95 °C for 40 min (1 mM EDTA, 0.05% Tween-20, pH 8), followed by cooling at room temperature for 20 min. After washing in distilled water and PBS containing 0.1% Tween-20 (PBS-T), endogenous peroxidase activity was blocked using the Dako Peroxidase Blocking Reagent according to the manufacturer’s instructions. Sections were then incubated with the primary antibody diluted in Dako Antibody Diluent with Background Reducing Components for 60 min at room temperature. The following primary antibodies were used: NDUFB8 (rabbit monoclonal, ab192878, 1:1000; Abcam, Cambridge, UK); SDHA (mouse monoclonal, Abcam, ab14715, 1:2000), UQCRC2 (mouse monoclonal, Abcam, ab14745, 1:1500), MT-CO1 (mouse monoclonal, Abcam, ab14705, 1:1000), ATP5F1A (mouse monoclonal, Abcam, ab14748, 1:2000) and VDAC1 (mouse monoclonal, Abcam, ab14734, 1:2000). After washing the slides were incubated with the Dako polymer-based secondary antibody for 60 min at room temperature.

Immunoreactivity was visualized using 3,3′-diaminobenzidine (DAB), and sections were counterstained with hematoxylin. Following differentiation in 3% HCl-alcohol and blueing under running tap water, sections were dehydrated through graded isopropanol, cleared in xylene, and mounted with a permanent mounting medium.

### Western blot

Supernatant of a 600 x g centrifugation of muscle homogenate was separated on 10% acrylamide/bisacrylamide gels and transferred to nitrocellulose membranes. Primary antibodies were: NDUFB8 (rabbit monoclonal, Abcam, ab192878, 1:1000), SDHA (mouse monoclonal, Abcam, ab14715, 1:2000), UQCRC2 (mouse monoclonal, Abcam, ab14745, 1:1000), MT-CO2 (mouse monoclonal, Abcam, ab79393, 1:1000), ATP5F1A (mouse monoclonal, Abcam, ab14748, 1:2000) and VDAC1 (mouse monoclonal, Abcam, ab14734, 1:1000). Blots were processed as previously described (31).

### Immunofluorescence staining of fibroblasts

Fibroblasts were cultured on chamber slides. Cells were fixed overnight in formalin and washed 3×3 min with PBS-T (136 mM NaCl, 2.7 mM KCl; 8 mM Na2HPO4; 1.4 mM KH2PO4). Antigen retrieval was performed in antigen retrieval buffer (1 mM EDTA, 0.05% Tween-20, pH 8) at 95 °C for 40 min, followed by 3×3 min PBS-T washes. Primary antibodies were diluted in DAKO antibody diluent and applied for 1 h at room temperature. The antibodies used were: NDUFB8 (mouse monoclonal, Abcam, ab110242, 1:100); SDHA (mouse monoclonal, Abcam, ab14715, 1:400), UQCRC2 (mouse monoclonal, Abcam, ab14745, 1:400), MT-CO1 (mouse monoclonal, Abcam, ab14705, 1:100), ATP5F1A (mouse monoclonal, Abcam, ab14748, 1:400). and VDAC1 (rabbit polyclonal, Abcam, ab15895, 1:400). After 3×3 min PBS-T washes, secondary antibodies were applied for 1 h at room temperature: Alexa Fluor 488 anti-mouse (ThermoScientific, Waltham, U.S.A., A21202) and Alexa Fluor 594 anti-rabbit (ThermoScientific, A21207). Nuclei were counterstained with DAPI for 10 min. Slides were rinsed 3× with ddH₂O and mounted in DAKO Fluorescence Mounting Medium.

### Nanopore long-read sequencing of PCR amplicons

#### Long-range PCR

Muscle was digested with 80 µl proteinase K (1 mg/ml) at 60 °C for 60 min and heat inactivated at 95 °C for 10 min. Two long-range PCR products of mtDNA were amplified from proteinase K-digested muscle using the following two primer sets: Primer set A: forward primer: 5’-CACCAGCCTAACCAGATTTCA-3’, reverse primer: 5’-TGGTACCCAAATCTGCTTCC-3’. Primer set B: forward primer: 5’-GGCTCACATCACCCCATAAA-3’, reverse primer: 5’-CGTGTGGGCTATTTAGGCTTT-3’ (Microsynth, Balgach, Switzerland) as described previously (32). Briefly, for each PCR reaction 1 µl of proteinase K-digested muscle, 1x LongAmp Taq Mastermix (New England Biolabs, NEB, Frankfurt am Main, Germany) and nuclease free water were mixed to a final volume of 25 µl. PCR conditions were 94 °C for 30 s, followed by 40 cycles of 94 °C for 30 s, 58 °C for 60 s and 68 °C for 13 min. Each long-range PCR reaction was cleaned using the Monarch® PCR & DNA cleanup kit (5 μg, NEB). 500 ng of each PCR reaction were forwarded to nanopore sequencing library preparation.

#### Generation of short PCR amplicons

Isolated fibroblasts were digested with 100 µl proteinase K (1 mg/ml) at 60 °C for 60 min and heat inactivated at 95 °C for 10 min. DNA was isolated from proteinase K-digested fibroblasts, buccal swab and urine using the Maelstrom 4810 (Tanbead, Taoyuan City, Taiwan) automated DNA extractor and OptiPure Blood DNA Auto Tube (M61ES46). DNA from blood was isolated using the EZ2 Connect (Qiagen, Venlo, The Netherlands). From each sample a 1080 bp long amplicon spanning the start codon region of *MT-CYB* was amplified using the following primer sequences: forward primer: 5’-TCCTCCCGAATCAACCCTGAC-3’, reverse primer: 5’-ATAGGAGGTGGAGTGCTGCTAG-3’ (Microsynth). For each DNA sample 0.5 µl DNA, 1x iQ SYBR Green Supermix (Bio-Rad, Hercules, U.S.A.) and 0.5 µM of forward and reverse primer and nuclease-free water were mixed to a final reaction volume of 15 µl. PCR conditions were 1 cycle at 95 °C for 30 s, followed by 40 cycles of 95 °C for 5 s and 62 °C for 40 s, followed by one cycle of 25 °C for 10 s. Each PCR reaction was cleaned using the Monarch® PCR & DNA cleanup kit (5 μg) following manufacturer’s instructions and 1µg of each PCR reaction was forwarded to nanopore amplicon sequencing library preparation.

#### Nanopore amplicon sequencing

For nanopore amplicon sequencing library preparation, the Native Barcoding kit SQK-NBD114.96 (Oxford Nanopore Technology, ONT, Oxford, United Kingdom) was used as described previously (32). For clean-up after sequencing adapter ligation, either Long Fragment Buffer (ONT) for amplicons > 3 kb or Short Fragment Buffer (ONT) for amplicons < 3 kb was used. The prepared sequencing library was loaded to a PromethION Flow Cell DNA (FLO-PRO114M, ONT) and sequenced on a P2 Solo device.

### Fluorescence-Activated Cell Sorting (FACS)

Fibroblasts were cultured in a T75 flask (Greiner Bio-One, product no. 658175) till semi-confluency. Medium was discarded and cells were overlayed with 0.1% trypsin/2 mM EDTA pH 7.4. After detachment cells were washed with Hanks balanced salt solution (HBSS, Sigma, centrifugation at 500 x g, 5 min), resuspended in HBSS and counted using a NucleoCounter-250 according to the manufacturer instructions (ChemoMetec, Allerod, Denmark). One and a half million cells were pipetted into a 5 ml Falcon tube and centrifuged (500 x g, 5 min). Supernatant was discarded, the cell pellet was resuspended in 50 µl HBSS and cells were fixed by adding 1.0 ml 4% buffered paraformaldehyde, pH 7.4, dropwise under constant swirling. Cells were stored overnight (O.N.) at 4 °C. Next day cells were washed twice with PBS/0.1% Tween 20 and once with antigen retrieval buffer followed by antigen retrieval for 60 min at 85 °C in the same buffer (10 mM Tris, 1 mM EDTA pH 9, 0.05% Tween 20). After cooling to room temperature (R.T.), cells were washed three times with PBS/0.1% Tween 20 (1000 x g, 5 min). Before the primary antibody, 100 µl blocking buffer (PBS, 5% normal goat serum, 0.5% Tween 20, was added to the cells and vortexed. After 1 h at room temperature, 100 µl antibody mixture was added (anti-ubiquinol-cytochrome c reductase core protein 1 antibody, Abcam, ab110252 and anti-VDAC1/Porin+VDAC2+VDAC3 antibody, Abcam, ab15895) both 1:1000 diluted in blocking buffer. Cells were resuspended and stored O.N. at 4 °C. Samples without one of the primary antibodies or both antibodies were used as negative controls. Next day cells were washed three times with PBS, 0.1% Tween 20 (1000 x g, 5 min) and incubated with a 100 µl mixture of goat anti-mouse IgG1 AF647 and goat anti-rabbit IgG AF488 secondary reagents (ThermoFisher, products A-21240 and A-11034, respectively), both diluted 1:2000 in blocking buffer. After 2 h at R.T. in the dark cells were washed three times with PBS, 0.1% Tween 20 (1000 x g, 5 min). Next, 0.5 ml PBS, 1.0% bovine serum albumin, 0.1% Tween 20 containing 5 µM DAPI was added and stored O.N. at 4 °C in the dark. Next day cells were filtered over a 50 µm mesh Filcon (BD Biosciences, San Jose) before cell sorting using a FACSAria III (BD Biosciences). The violet, blue and red lasers were used for excitation. The following optical filters were used to collect DAPI, AF488 and AF647 fluorescence, respectively: 450/50 nm, 530/30 nm and 667/30 nm. A 100 µm nozzle was used during sorting at 20 psi and a drop frequency of 30.1 kHz. A live gate was set on the DAPI pulse width vs. DAPI pulse area dot plot allowing selection of single cells during sorting.

### Sequence analysis of FACS-sorted fibroblasts

Cells sorted into either a complex III positive population (201,992 cells) or complex III negative population (4850 cells) were resuspended in 150 µl or 25 µl of proteinase K solution (1 mg/ml), respectively. The samples were incubated at 60 °C for 18 h, followed by heat inactivation at 95 °C for 10 min. 1 µl of each reaction was mixed with 1x iQ SYBR Green Supermix (Bio-rad), 0.2 µM of forward and reverse primer (Forward: 5’-CGACCAATGATATGAAAAACCA-3’, Reverse: 5’-GGGAGGTCGATGAATGAGTG-3’; Microsynth) and nuclease-free water to a final volume of 15 µl. PCR-reaction conditions were 1 cycle 95 °C for 60 s, 40 cycles of 95°C for 5 s and 62 °C for 30 s, 1 cycle of 95 °C for 60 s, 1 cycle of 72 °C for 60 s, followed by a melt curve from 65 to 95 °C with 0.5 °C increment per second. PCR-products were cleaned using the Monarch® PCR & DNA cleanup kit (5 μg, NEB) according to manufacturer’s instructions.

To quantify the m.14749G>A variant levels, nanopore amplicon sequencing using the native barcoding kit (SQK-NBD114.96, ONT) was performed. 1 µg PCR amplicon of each sample was mixed with 1.2 µl NEBNext Ultra II End-prep Reaction Buffer (NEB), 0.50 µl NEBNext Ultra II End-prep Enzyme Mix (NEB) and nuclease-free water to a final reaction volume of 10 µl. Each reaction was incubated at 20 °C for 5 min, followed by 65 °C for 5 min. 7.5 µl of each sample were forwarded to barcoding and sequencing adapter ligation as described in the section “Nanopore amplicon sequencing”. The sequencing library was loaded to a PromethION Flow Cell RNA (FLO-PRO004RA, ONT) and sequenced on a P2 Solo device.

### Nanopore direct long-read RNA sequencing

For nanopore direct RNA sequencing, total RNA was isolated from fibroblasts and long-read sequenced using the direct RNA Sequencing kit (SKQ-RNA004, ONT) as described previously (33). Briefly, trypsinized fibroblasts were washed in 1x PBS and the cell pellet resuspended in 100 µl LB1 (NucleoSpin RNA Plus XS, Machery-Nagel, Düren, Germany) and total RNA isolated according to manufacturer’s instructions. The sequencing library was loaded to a PromethION Flow Cell RNA (FLO-PRO004RA, ONT) and sequenced on a P2 Solo device.

### Nanopore direct long-read cDNA sequencing

For direct cDNA sequencing, total RNA was isolated from fibroblasts. Trypsinized fibroblasts were washed in 1x PBS, pelleted and PBS removed. The cell pellet was resuspended in 700 µl QIAzol Lysis Reagent (miRNeasy Micro Kit, Qiagen). The pellet was stored at -80 °C until isolation of RNA. Purification of total RNA including miRNA was performed according to the manufacturer’s instructions. The RNA was eluted in 20 µl RNase free water. For direct cDNA sequencing, 7.5 µl of RNA sample were mixed with 1 µl 10 mM dNTPs (NEB) and 2.5 µl 2 µM VN primer 5’-P-ACTTGCCTGTCGCTCTATCTTCTTTTTTTTTTTTTTTTTTTTVN-3’ (Microsynth, HPLC purified), incubated at 65 °C for 5 min and snap cooled on a precooled metal rack. To the sample, 5x RT Buffer (ThermoScientific), 1 µl Murine RNase Inhibitor (NEB), 1 µl nuclease-free water and 2 µl of 10 µM Strand-switching primer 5’-TTTCTGTTGGTGCTGATATTGCTmGmGmG-3’ (Microsynth, HPLC purified) were added and incubated at 42 °C for 2 min. Then, 400 units of Maxima H Minus Reverse Transcriptase (ThermoScientific) were added. For reverse transcription and strand-switching, the reaction was incubated at 42 °C for 90 min, followed by heat inactivation at 85 °C for 5 min and hold at 4 °C. Next, 1 µl of RNase Cocktail Enzyme Mix (ThermoScientific) was added and the reaction was incubated at 37 °C for 10 min. For clean-up, 0.8x AMPure XP beads were added and the sample placed on a rotator mixer for 5 min at RT. The sample was pelleted on a magnet and washed twice with 200 µl of 80% ethanol without disturbing the pellet. The beads were briefly centrifuged and residual ethanol removed. The pellet was resuspended in 20 µl of nuclease-free water and incubated on a rotator mixer for 10 min at RT. The beads were pelleted on a magnet and 20 µl eluate removed. To the eluate, 1x LongAmp Taq Master Mix (NEB), 2 µl of 10 µM PR2 Primer 5’-P-TTTCTGTTGGTGCTGATATTGC-3’ (Microsynth, HPLC purified) and 3 µl nuclease-free water were added. The reaction was incubated at 94 °C for 1 min, followed by 50 °C for 1 min and 65 °C for 15 min. For the clean-up, 0.8x AMPure XP beads were added and the reaction incubated for 5 min on a rotator mixer. The sample was washed twice with 200 µl of 80% ethanol, as described in the previous clean-up step. The pellet was resuspended in 21 µl of nuclease-free water and incubated on a rotator mixer for 10 min at RT. 20 µl of the eluate were forwarded to sequencing library preparation using the Ligation Sequencing kit V14 (SQK-LSK114, ONT). 20 µl of eluate, 7 µl of NEBNext Ultra II End Prep Reaction Buffer (NEB) and 3 µl of NEBNext Ultra II End Prep Enzyme Mix (NEB) and 30 µl nuclease-free water were mixed. The reaction was incubated at 65 °C for 5 min, followed by 25 °C for 5 min. To the reaction, 1x AMPure XP beads were added and incubated on a rotator mixer for 5 min. The reaction was washed twice with 200 µl of 80% ethanol as described in the previous clean-up step. The beads were resuspended in 61 µl nuclease-free water and incubated for 2 min at RT. Beads were pelleted on a magnet and 61 µl eluate retained. Next, 60 µl of the eluate were mixed with 5 µl of Ligation Adapter (SQK-LSK114, ONT), 25 µl Ligation Buffer (SQK-LSK114, ONT) and 10 µl NEBNext Quick T4 DNA Ligase (NEB) and incubated for 10 min at room temperature. 40 µl AMPure XP beads were added and the mix incubated for 5 min on a rotator mixer. Beads were washed twice with 250 µl of Short Fragment Buffer (ONT) by resuspending the beads. Beads were pelleted and the supernatant removed. Finally, the cDNA was eluted by resuspending the beads in 25 µl Elution buffer (ONT) and incubation for 10 min at room temperature. The cDNA library was loaded on a PromethION Flow Cell DNA (FLO-PRO114M, ONT) on a P2 Solo for sequencing.

### Long-read data processing and statistical methods

#### Amplicon sequencing

Sequencing data was basecalled and aligned to the human reference genome GRCh38 (NCBI, https://www.ncbi.nlm.nih.gov) in MinKNOW (v.24.11.10-25.05.14, depending on acquisition date) using the high accuracy basecalling model (hac), discarding reads with Phred score < Q9. Reads were sorted and index using SAMtools (v.1.21) (34) and visualized using the integrative genomics viewer (IGV) v.2.19.7 (35). Read counts for position m.14749 were extracted using bam-readcount (v.1.0.1) (36) with parameters “-q 0 -b 0”.

#### Direct RNA sequencing

Basecalling of sequencing data was conducted in MinKNOW (v.24.11.10-25.05.14) using the high accuracy basecalling model (hac) and reads with Phred score < Q9 were discarded. For transcript quantification, raw fastq files were aligned with minimap2 (v.2.30-r1287) (37,38) in Oxford Nanopore mode “-ax map-ont” to mitochondrial transcript sequences, retaining up to 100 secondary alignments per read “-N 100” and “--eqx” to output =/X CIGAR operators for sequence match/mismatch. Mitochondrial transcript sequences were extracted from the human mitochondrial genome (NC_012920.1) using a custom annotation of mitochondrial transcripts. To generate the custom annotation (Supplementary table S3), the GENCODE V49 annotation (GENCODE, https://www.gencodegenes.org) of protein coding mitochondrial transcripts was modified with reported 5’ untranslated regions (UTRs) and 3’-UTRs of mitochondrial transcripts (3) and extended with the most abundant unprocessed *ND5-CYB* transcript (transcript boundaries obtained by manual inspection in IGV (v.2.19.7)). Alignments were converted to bam format using SAMtools (v.1.21). Transcripts were quantified with Oarfish (v.0.10.0) (39) in alignment mode (-a), NanoCount filters “--filter-group nanocount-filters and modelling positional coverage bias (--model-coverage). At the 3’-end of the transcripts a strict maximum end distance filter, requiring 3’ alignment ends to fall withing 50 nucleotides of the annotated transcript ends (--three-prime-clip 50), was applied. Strict 3’-end filtering reflects direct RNA sequencing biology, as it is based on poly(A)-capture and sequencing proceeds from 3’->5’ direction. The other filter options of Oarfish were kept at default. Differential transcript expression analysis of mitochondrial transcripts was conducted with standard DESeq2 workflow (v.1.50.2) (40) in R (v.4.5.3), comparing patient and control samples (design ∼condition; supplementary table S4). Normalized counts (median-of-rations normalization, counts: dds, normalized = true) were extracted (Supplementary table S5). The counts of unprocessed *ND5-CYB* transcript, the transcript of a priori interest in this study, were reported descriptively. For visualization of the direct RNA sequencing data in IGV (v.2.19.7) a random subset of 1 million reads was generated from fastq files using seqtk sample and seed “-s100” (https://github.com/lh3/seqtk, v.1.3-r106). Resulting fastq files were aligned against the human reference genome GRCh38 using minimap2 (v.2.30-r1287) and parameters “-ax splice -uf -k14” and sorted and indexed using SAMtools (v.1.21). For the analysis of the read counts (A, C, G or T) at position m.14749, the full direct RNA sequencing fastq file of the patient was aligned against the human reference genome GRCh38 using minimap2 (v.2.30-r1287) with parameters “-ax splice -uf -k14” and sorted and indexed using SAMtools (v.1.21). Read counts for position m.14749 were extracted using bam-readcount (v.1.0.1) with parameters “-q 0 -b 0” from sorted bam files. Two-sided Fisher’s exact test to compare nucleotide composition at position m.14749 in direct RNA sequencing data to mtDNA sequencing data from fibroblasts was performed on raw nucleotide counts in GraphPad Prism (v.10.1.2).

#### Direct cDNA sequencing

Direct cDNA sequencing data was basecalled with standalone Dorado (v.1.1.1) and parameter “–min-q 9” and “–no-trim” to preserve adapter/primer sequences for identification, orientation and trimming of full-length transcripts using Pychopper v2 (v2.7.10). Full-length and rescued reads output were pooled and aligned with minimap2 (v.2.26-r1175) against GRCh38 using parameters “-ax splice -uf -G1k”. Aligned reads were sorted and indexed using SAMtools (v.1.18) (34) and visualized in IGV (v.2.19.7). Counts of unprocessed *ND5-CYB* transcripts and mature *MT-CYB* transcripts carrying m.14749G or m.14749A were extracted as observed in IGV (v.2.19.7).

#### *MT-CYB* start codon region conservation analysis

Mitochondrial genome sequences of selected vertebrates were downloaded from NCBI (https://www.ncbi.nlm.nih.gov/). The start codon region of *MT-CYB* spanning ± 25 nucleotides up- and downstream of the *MT-CYB* start codon was extracted using SAMtools faidx (v.1.18). Multiple sequence alignment of the *MT-CYB* start codon region was performed in Jalview (v.2.11.5.2) (41). PhyloP conservation scores for *MT-CYB* chrM:14722-14772 were downloaded from the UCSC Genome Browser (https://genome.ucsc.edu/; track phyloP100way, genome build hg38). Scores were visualized using a custom Python script (Python v.3.10.11, matplotlib v.3.7.2.)

### Artificial intelligence

AI-assisted language editing tools (ChatGPT, https://chatgpt.com/; Claude, https://claude.ai/; DeepL, https://www.deepl.com) were used to improve grammar, clarity and readability of this manuscript. The authors reviewed and take full responsibility for all content.

## RESULTS

### Case report

The male patient was born after uneventful pregnancy to unrelated Caucasian parents. Both parents and two older siblings have no medical concerns. Postnatal adaption, growth trajectory and achievement of developmental milestones was age-adequate. Since infancy, exercise intolerance was noticed. Examinations at the age of 14 years, including ECG, cardiac ultrasound, chest X-ray, pulmonary function testing, abdominal ultrasound, cranial MRI, as well as laboratory testing (whole blood counts, liver and kidney function, creatine kinase), were unremarkable. Cycle ergometry showed 48% of predicted target workload. However, no further investigations were initiated until the age of 22 years when the patient suffered generalized muscle weakness, respiratory insufficiency requiring intensive care unit (ICU) admission but no artificial ventilation upon Influenza A infection. At this point, the serum lactate level was measured for the first time and found to be significantly elevated at 22 mmol/l (ref 0.5-2.2 mmol/l). The patient clinically recovered within 5 days and was referred for further investigation of a suspected mitochondrial disease. Currently, at 24 years of age, he is working full-time as a technical draftsman. He has a very sedentary lifestyle and uses the car for even the shortest distances. His muscle strength is unremarkable, he shows no ptosis or myopathic facies and continues to experience marked exercise intolerance. His maximum walking distance is 363 m in the 6-minute walking test (below p3). He does not show any signs of non-muscular involvement upon history taking, physical examination, laboratory testing and extensive organ screening. His resting lactate is regularly around 4 mmol/l (ref 0.5-2.2 mmol/l).

### Trio exome sequencing from blood did not reveal disease-causing variants

Trio exome sequencing from blood was performed but no (likely) pathogenic variant in mitochondrial or nuclear genes could be identified. As the clinical and metabolic presentation was highly suspicious for a mitochondrial myopathy, a muscle biopsy was performed and the mitochondrial energy metabolism was investigated.

### Mitochondrial energy metabolism in muscle unmasking complex III deficiency

In the functional analysis of mitochondrial energy metabolism in muscle using radiochemical substrate oxidation, reduced activity was observed for substrate combinations that produce a high amount of reduced redox equivalents (e.g., pyruvate + malate). In contrast, those reactions producing a smaller amount of reduced redox equivalents (pyruvate + carnitine) were less affected. In the individual enzyme measurements, the activity of complex III in particular was significantly reduced. Complex I activity was also somewhat reduced. In summary, a marked reduction in the activity of complex III of the respiratory chain was found in the muscle biopsy (Supplementary Table S1 and S2). Immunohistochemical staining of skeletal muscle revealed absence or severe reduction of complex III staining in approximately 90% of muscle fibres. Furthermore, a decrease of complex I staining was observed in most muscle fibres (Figure 1A). A western blot of muscle tissue showed a loss of UQCRC2, a complex III subunit, and a reduced amount of NDUFB8, a complex I subunit (Figure 1B and 1C) in muscle homogenate, consistent with the immunohistochemical staining.

**Figure 1:**
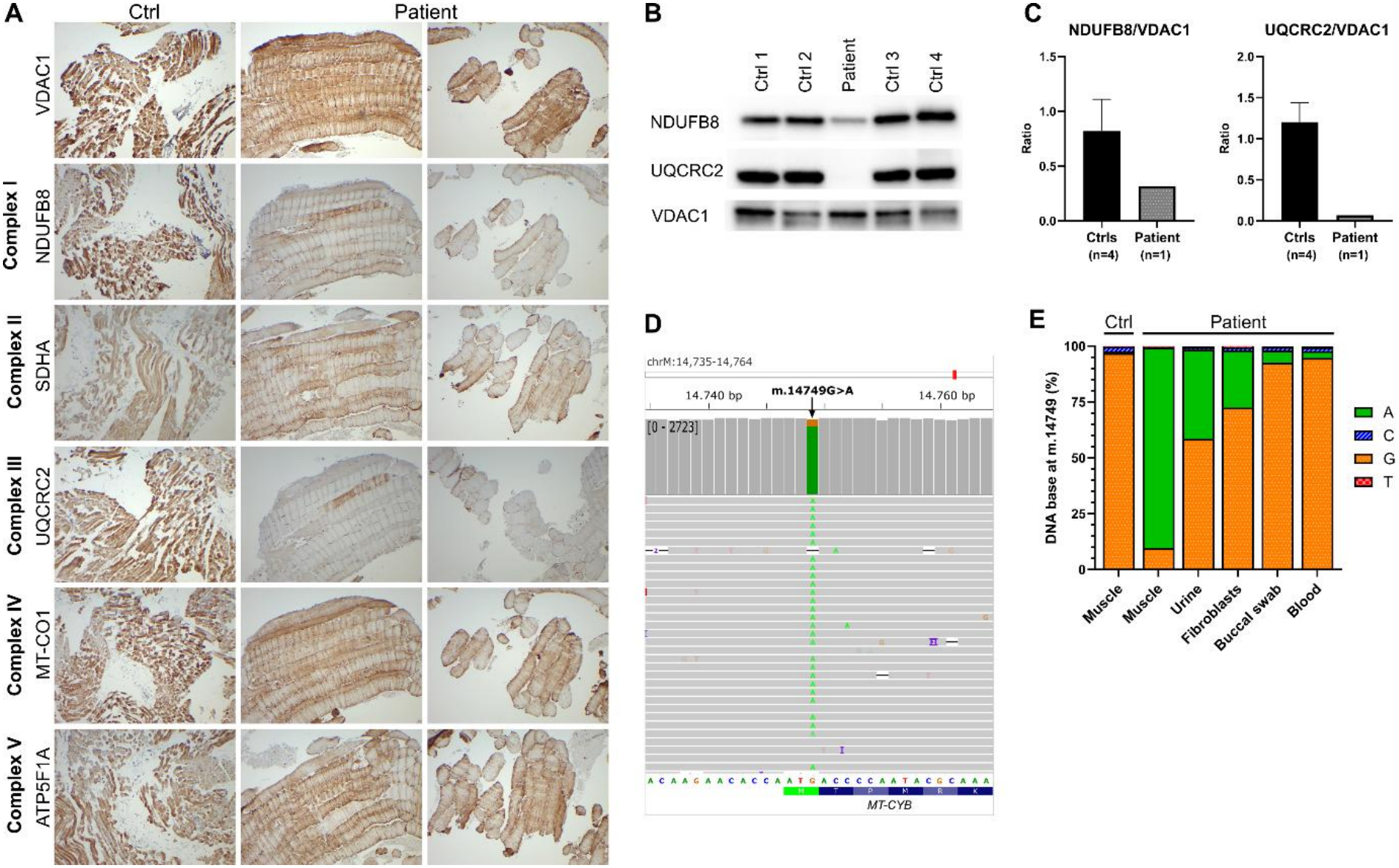
Investigation of muscle tissue of the patient. (A) Immunohistochemical staining of VDAC1 and mitochondrial oxidative phosphorylation (OXPHOS) subunits NDUFB8, SDHA, UQCRC2, MT-CO1 and ATP5F1A in muscle of the patient and a control. (B) Expression of OXPHOS subunits NDUFB8, UQCRC2 and VDAC1 in muscle tissue of the patient and controls determined by western blot. (C) Quantification of UQCRC2 and NDUFB8 expression in muscle tissue by densitometric analysis of the western blot. Data show the mean of patient (n = 1) and controls (n = 4). Error bars show the standard deviation (SD). (D) Representative Integrative Genomics Viewer (IGV) track displaying nanopore mtDNA sequencing reads from muscle of the patient aligned to the human mitochondrial reference genome. The start codon region of *MT-CYB* is shown. Gray horizontal bars represent aligned reads, with mismatched bases indicated by coloured letters (A: green, G: orange, C: blue, T: red). (E) Heteroplasmy levels of the start codon variant m.14749G>A in muscle, urine, fibroblasts, buccal swab and blood of the patient (n=1) and in muscle of controls (n = 3) quantified by nanopore sequencing.

### A novel start codon variant m.14749G>A in *MT-CYB*

Nanopore sequencing of mtDNA from muscle revealed a novel variant m.14749G>A in the mitochondrial gene *MT-CYB* coding for cytochrome b at 90% variant level (Figure 1D and 1E). The mtDNA variant was absent in blood of the mother (coverage 495-fold). Additional sample specimens of the patient were examined by nanopore sequencing of amplicons spanning the start codon region of *MT-CYB*. The heteroplasmy levels of the variant m.14749G>A were 40% in urine, 26% in the patient’s skin fibroblasts, 5% in buccal swab, and 3% in blood (Figure 1E).

### A mosaic pattern of complex III deficiency correlates with m.14749G>A variant heteroplasmy level

Immunohistochemical staining of muscle tissue revealed approximately 90% of muscle fibres with complex III deficiency (UQCRC2), while approximately 10% of the muscle fibres had normal staining of UQCRC2 (Figure 1A). This aligned with the determined 90% start codon variant level (m.14749G>A) in muscle mtDNA (Figure 1D and 1E). Similarly, immunofluorescence staining of patient-derived skin fibroblasts revealed a distinct fibroblast population with strongly reduced staining for UQCRC2. Moreover, NDUFB8 staining was reduced in some fibroblasts and in very few fibroblasts MT-CO1 staining was absent (Figure 2A). Approximately one third of the fibroblasts showed complex III deficiency, which aligned closely with the detected mtDNA variant level of 26% in fibroblasts tested at the same passage number. We observed that prolonged cell culture reduced variant levels in fibroblasts. This suggests negative selection against complex III-deficient fibroblasts. Due to the mosaicism observed in muscle fibres and fibroblasts for complex III deficiency, we hypothesised that the complex III negative cell population would carry a high proportion of the m.14749G>A variant. To confirm this, we performed fluorescence-activated cell sorting (FACS) of fibroblasts of the patient stained with an UQCRC1 antibody. A complex III positive (UQCRC1-high) and a complex III negative (UQCRC1-low/deficient) fibroblast population were separated, collected, and used for variant quantification using nanopore amplicon sequencing (Figure 2B). In the complex III positive fraction, the amount of the m.14749G>A variant was 2%, while in the complex III negative fraction the amount of the m.14749G>A variant was 84% (Figure 2C). Therefore, high m.14749G>A start codon variant levels directly correlated with complex III deficiency in patient fibroblasts.

**Figure 2:**
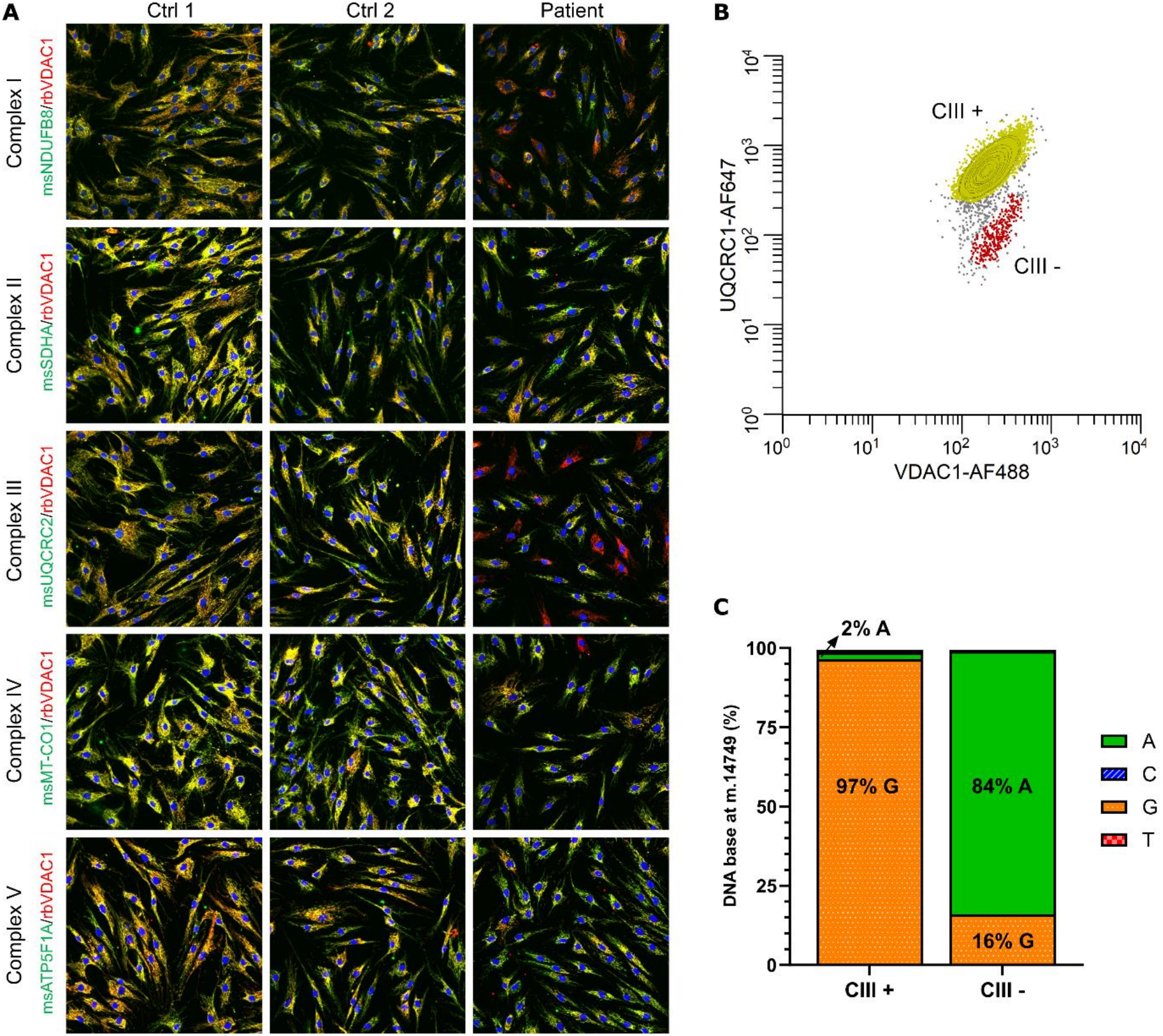
Investigation of the OXPHOS complexes in skin fibroblasts of the patient. (A) Immunofluorescence analysis of patient-derived skin fibroblasts. OXPHOS subunits (NDUFB8, SDHA, UQCRC2, MT-CO1, and ATP5F1A) are stained in green. VDAC1 serves as mitochondrial marker (red). Nuclei are counterstained with DAPI (blue). (B) Sorting of fibroblast populations based on UQCRC1 expression. Fibroblasts were simultaneously stained for the Complex III subunit UQCRC1 (AF647, olive), VDAC1/Porin (AF488, red) and DNA (DAPI). Cells were sorted into UQCRC1-high (complex III positive, olive) and UQCRC1-low/deficient (complex III negative, red) fractions. (C) Quantification of m.14749G>A variant levels of complex III-positive and -negative fractions (sorted as in B) using nanopore amplicon sequencing. Bar plot shows the DNA base composition at mitochondrial position m.14749 for the two sorted fractions.

### The variant m.14749G>A abolished processing between *MT-ND5* and *MT-CYB*

The variant m.14749G>A identified in the patient was located at position three of the *MT-CYB* start codon and resulted in a start codon change from AUG to AUA. In the MITOMAP database (https://www.mitomap.org; accessed August 2026) no variants are reported at position m.14749, and the AUG start codon for *MT-CYB* is conserved in vertebrates (Figure 3A and 3B). The junction between *MT-ND5* and *MT-CYB* is one of the three non-canonical junctions which are cleaved by FASTKD5 (Figure 3C) and cleavage of the *MT-CYB* transcript at its 5’-end is essential for its translation (13,42).

**Figure 3:**
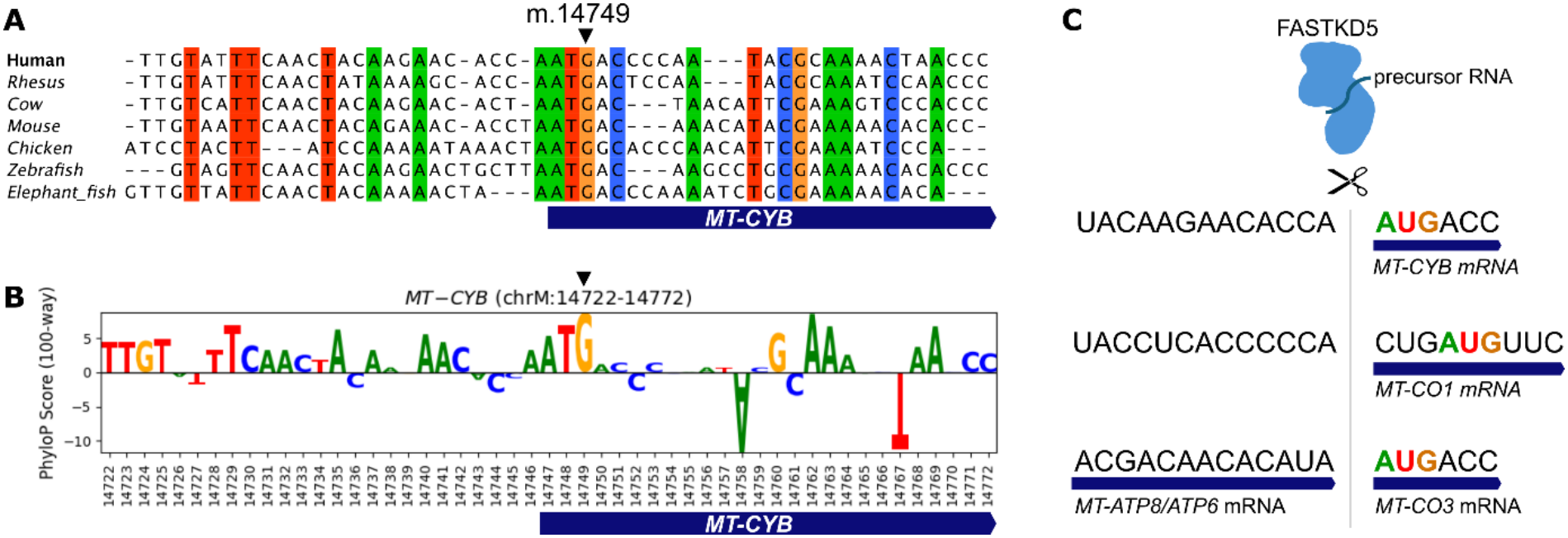
Conservation of the *MT-CYB* start codon at the non-canonical junction between *MT-ND5 and MT-CYB*. (A) Phylogenetic conservation of the AUG start codon of *MT-CYB* in selected vertebrates. Position m.14749 is highlighted. (B) 100-way vertebrates phyloP score of conservation at and around the *MT-CYB* start codon. PhyloP > 5: slower than expected evolution; PhyloP < 5: faster than expected evolution. Position m.14749 is highlighted. Data obtained from the UCSC Genome Browser (phyloP100way) and plotted using a custom Python script. (C) Non-canonical junctions in human mitochondrial RNA cleaved by FASTKD5. The cleavage sites at the *MT-ND5-MT-CYB* junction, the 5’ end of *MT-CO1* and the *MT-ATP8/ATP6-MT-CO3* junction are depicted and the start codon at each site highlighted.

Due to the decreased complex III in the patient, we hypothesised the silent start codon variant m.14749G>A in *MT-CYB* impairs processing into mature *MT-CYB* mRNA. Nanopore direct long-read RNA sequencing revealed an increased number of unprocessed *MT-ND5*-*MT-CYB* transcripts (for simplification abbreviated as *ND5-CYB* in text and figures) in patient fibroblasts compared to controls (Figure 4A and 4B). The unprocessed *ND5*-*CYB* transcripts spanned the entire *ND5-CYB* locus or beyond and occurred in both patient and controls (Figure 4A and 4B). These are expected to a small extent, as mitochondrial RNA processing is a continuous process. However, in patient fibroblasts, there was a 4.9-fold (log₂FC = 2.28; supplementary table S4) increase of unprocessed *ND5*-*CYB* transcripts compared to controls (Figure 4C). Moreover, 70% of the unprocessed *ND5-CYB* transcripts carried the variant m.14749G>A (Figure 4D). Compared with its frequency at the mtDNA level (17% A, 80% G, 2% C, 1% T), the m.14749G>A variant was significantly enriched in unprocessed *ND5-CYB* transcripts (70% A, 29% G, 0% C, 1% T; Fisher’s exact test performed on raw nucleotide counts, p < 0.001; Figure 4D).

**Figure 4:**
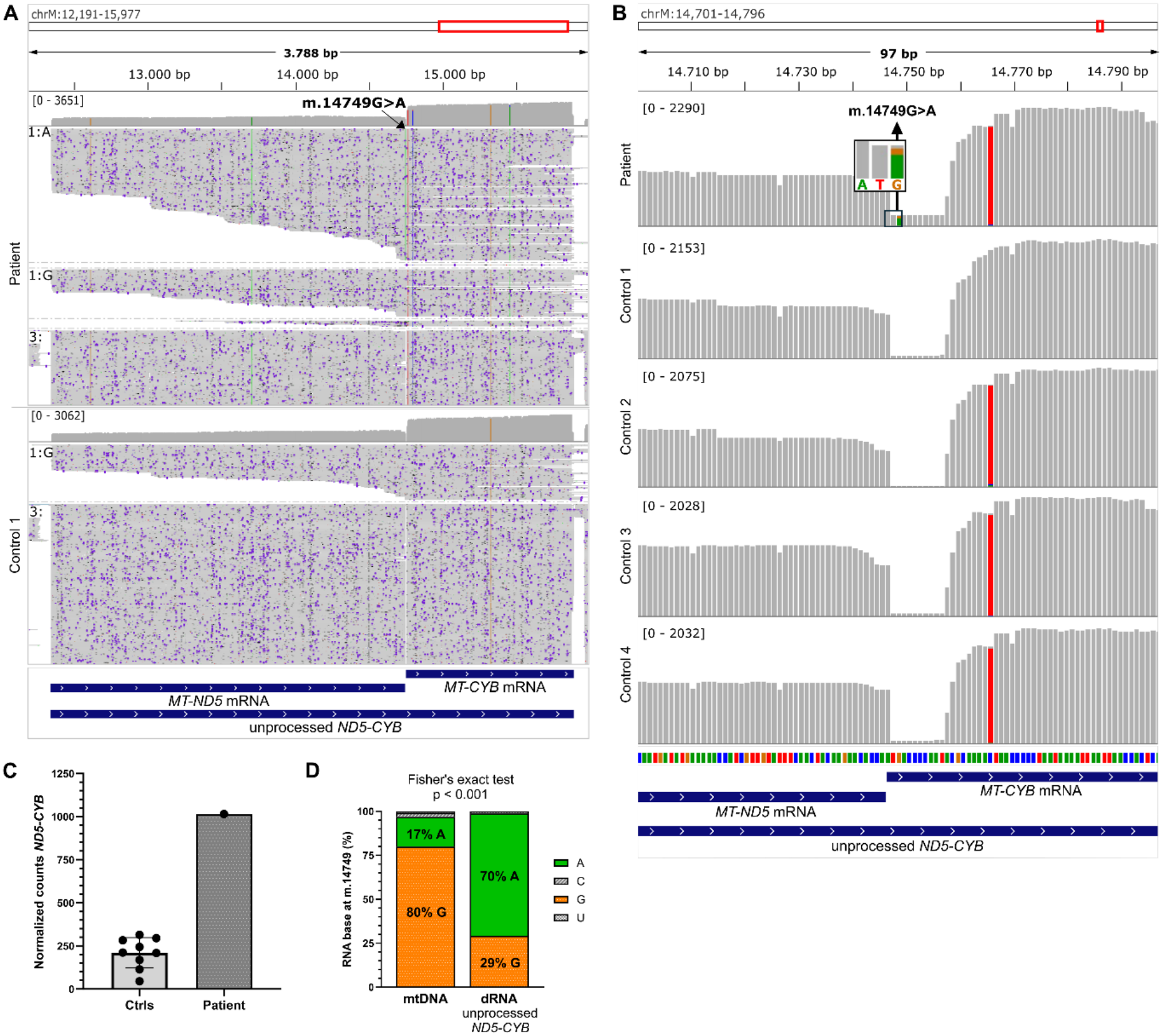
Direct RNA sequencing of the non-canonical junction between *MT-ND5 and MT-CYB* in fibroblasts. (A) Representative IGV track displaying direct RNA sequencing reads aligned to the human mitochondrial reference genome of the patient (top) and a control (bottom). Reads are sorted by base at position m.14749 which is equal to the start codon variant m.14749G>A identified in the patient. Gray horizontal bars represent aligned reads, with mismatched bases indicated by colour. A subset of 1 million sampled reads is shown. (B) Read coverage visualization of the non-canonical processing site between *MT-ND5* and *MT-CYB*. Sequencing reads were aligned to the human mitochondrial reference genome (therefore U is displayed as T). Coverage tracks were generated using a subset of 1 million reads. Top: Patient carrying the variant m.14749G>A (highlighted, green) at the start codon of *MT-CYB* (AUG>AUA). Bottom: Four control samples. Gray vertical bars represent sequencing depth (coverage), and coloured ticks indicate base mismatches. (C) Normalized read counts of the unprocessed *ND5-CYB* transcript in the patient compared to controls. Read counts were quantified using Oarfish and normalized via DESeq2. Data represent the patient (n = 1) and controls (n = 9). (D) Frequency of the m.14749G>A variant in unprocessed *ND5-CYB* transcripts compared to variant frequency in mtDNA in fibroblasts of the same passage of the patient. Fisher’s exact test was performed on raw nucleotide counts.

According to our hypothesis, correctly processed, mature *MT-CYB* mRNAs would carry only m.14749G (AUG start codon). However, this could not be confirmed using nanopore direct RNA sequencing because the terminal 10–15 nucleotides of the 5′-end are generally absent from the sequencing data. This limitation arises because RNA is sequenced in the 3′ to 5′ direction, causing the ionic current signal to become unreadable as the RNA molecule exits the nanopore (43). To overcome this issue, we employed nanopore direct cDNA sequencing with a template-switching step to capture the 5’-end of transcripts. This method revealed that all correctly processed *MT-CYB* transcripts carried m.14749G, and therefore AUG, as start codon (n = 2 234 reads, 100% G). On the other hand, unprocessed *ND5*-*CYB* transcripts carried 73% m.14749A (n = 98 reads) and 26% m.14749G (n = 35 reads) (Figure 5A and B). The A-to-G ratio in unprocessed transcripts determined by direct cDNA sequencing (73% A, 26% G) closely matched the ratio obtained by direct RNA sequencing (70% A, 29% G), providing independent validation of the enrichment of the variant m.14749G>A in unprocessed *ND5-CYB* transcripts.

**Figure 5:**
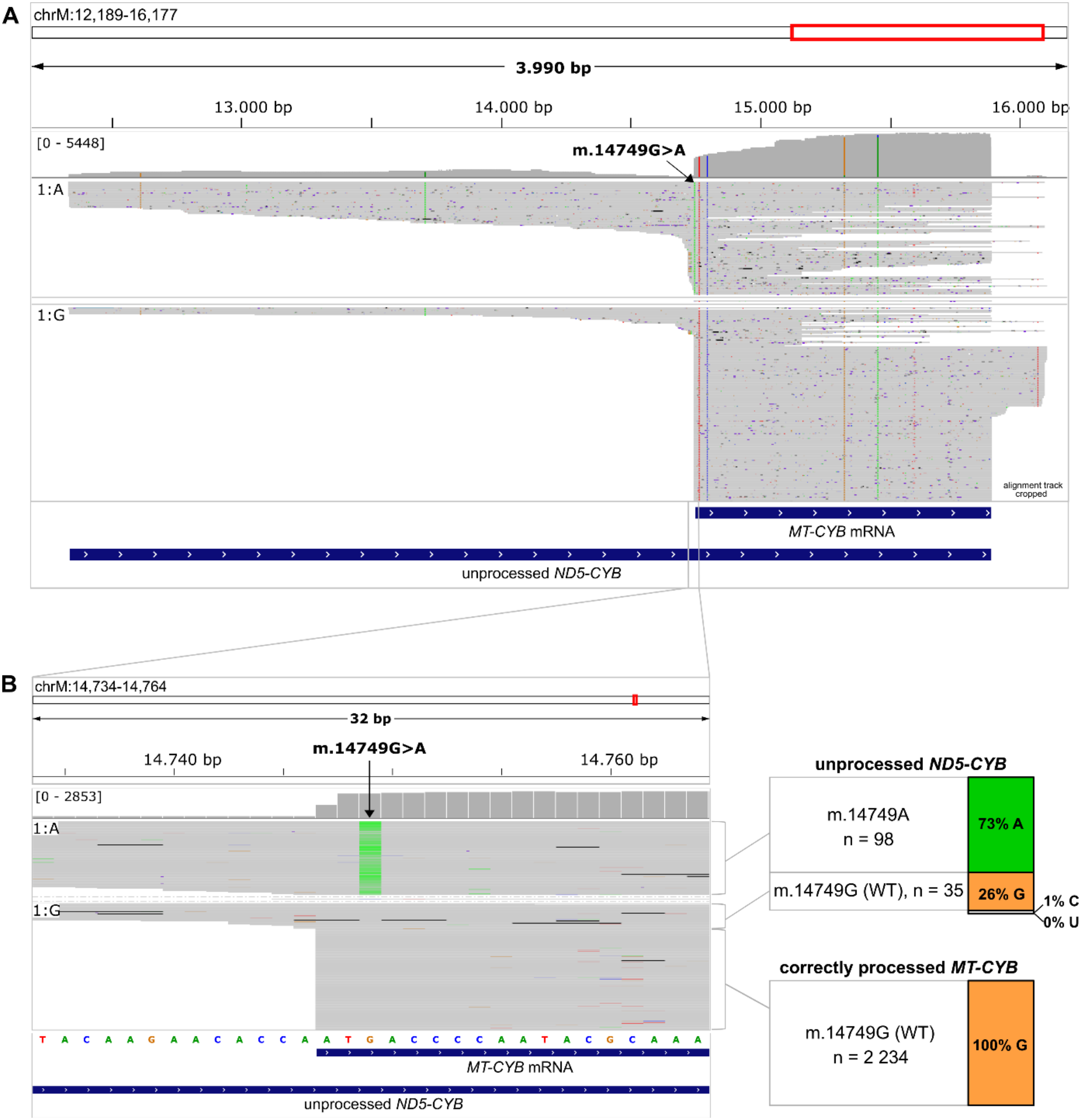
**Direct cDNA sequencing of the non-canonical junction between *MT-ND5* and *MT-CYB* in fibroblasts of the patient carrying the variant m.14749G>A**. (A) Representative IGV track displaying direct cDNA sequencing reads aligned to the human mitochondrial reference genome (therefore U is displayed as T). Reads are sorted by base at position m.14749. Gray horizontal bars represent aligned reads, with mismatched bases indicated by colour. (B) Enlarged view of the non-canonical processing site between *MT-ND5* and *MT-CYB* depicted in A. Reads are sorted by base at position m.14749. Gray horizontal bars represent aligned reads, with mismatched bases indicated by colour. The variant m.14749A is shown in green. Wild-type (WT) m.14749G is shown in grey/orange.

Taken together, these findings demonstrate a clear link between the m.14749G>A start codon variant and the mitochondrial RNA processing defect. The consequence of defective RNA processing is a functional impairment of complex III.

## DISCUSSION

This study identifies a previously unrecognised mechanism of human mitochondrial disease in which a silent start codon variant in the mitochondrial DNA disrupts non-canonical RNA processing. We demonstrate that the variant m.14749G>A in *MT-CYB* leads to a complete loss of non-canonical processing between *MT-ND5 and MT-CYB*. Therefore, we conclude that the guanine at position m.14749 in the start codon of *MT-CYB* is essential for cleavage of the *ND5–CYB* non-canonical junction and the subsequent release of leaderless *MT-CYB* mRNA. The failure to generate mature, leaderless *MT-CYB* transcripts causes a complex III deficiency and correlates with the phenotype of infantile-onset mitochondrial myopathy.

Human mitochondria can utilise several start codons for translation initiation: AUG, AUA and AUU (3). The variant m.14749G>A changes the start codon of *MT-CYB* from AUG to AUA. Therefore, this change would be considered silent based solely on its predicted consequence according to the vertebrate mitochondrial genetic code. However, our study shows that the third position of the *MT-CYB* start codon is a critical sequence element for mitochondrial RNA processing. The 5’-end of *MT-CYB* is one of the four non-canonical junctions in mitochondria which have no flanking tRNAs and instead require alternative, only partially understood processing mechanisms (6,13). A recent in vitro study showed that FASTKD5 alone is sufficient to cleave the three heavy-strand non-canonical junctions (13). Furthermore, the same study showed that certain sequence alterations at the non-canonical processing sites influence cleavage activity and specificity by FASTKD5. A sequence change affecting the *MT-CYB* start codon at the same position as found in our patient (AUG to AUA), led to reduced cleavage of the *ND5-CYB* junction and the formation of unspecific cleavage products (13). In our study we observed a complete loss of non-canonical processing when the AUA start codon was present in *MT-CYB*. The differing results between our study and the in vitro study and may reflect limitations the in vitro study, which used recombinant FASTKD5 and a synthetic RNA substrate. The synthetic substrate was of limited length (41 bp) and deviates largely from the natural *ND5*-*CYB* precursor RNA length, which could influence cleavage specificity (13). Furthermore, the in vitro cleavage assay cannot take additional cellular processes into account. In particular, FASTKD4 has been shown to affect processing of the *ND5-CYB* junction, as increased levels of unprocessed *ND5-CYB* transcripts were observed in FASTKD4 knockout cells (12,14,16). However, FASTKD4 does not possess endonuclease activity itself and it is unclear how it contributes to non-canonical processing (16). It is also possible that unspecific cleavage products are formed in a cell, but are quickly degraded or are not polyadenylated and therefore not captured by the oligo(dT) adapter-based RNA sequencing approach employed in our study. Further studies will be necessary to fully elucidate the molecular basis behind FASTKD5 substrate recognition and the role of additional factors like FASTKD4. Taken together, these findings suggest a possible secondary role of mitochondrial start codons for processing site recognition, apart from their regular function as translation start sites. It remains to be investigated whether the entire AUG start codon or only the guanine at the third position of the *MT-CYB* start codon guides the cleavage.

Failure of non-canonical processing of *MT-CYB* has direct functional consequences for mitochondrial translation (13,42). Studies of FASTKD5 knockout cells showed that the mitoribosome is unable to load to an unprocessed *MT-CYB* transcript carrying a 5’ untranslated region (UTR), resulting in a loss of MT-CYB translation (13,42).

Therefore, the downstream consequence of the processing defect caused by the variant m.14749G>A in our patient is a complex III deficiency due to the inability of mitochondria to translate cytochrome b from 5’-unprocessed *MT-CYB*. The processing defect caused by the start codon variant m.14749G>A affected not only the *MT-CYB* transcript but also the 3’-end maturation of the *MT-ND5* mRNA. However, as 5’-processing of *MT-ND5* is intact, we expect translation of *MT-ND5* from the unprocessed *ND5-CYB* transcript is not affected. This is in line with translation assay results in FASTKD5 knockout cells, where *ND5-CYB* processing was impaired, but no reduction in MT-ND5 protein levels was observed (13). Therefore, the observed complex I deficiency in the patient is most likely a consequence of the complex III deficiency. Complex III serves as an assembly factor for mitochondrial respiratory chain supercomplexes, therefore, a milder complex I deficiency is frequently observed alongside a complex III deficiency (30,44,45).

The role of the third position of the start codon for substrate recognition by FASTKD5 is possibly not restricted to the *MT-CYB* mRNA. Conservation of the AUG start codon in *MT-CO1* and *MT-CO3* mRNAs indicates that the mechanism could extend to these non-canonical processing sites, which are equally cleaved by FASTKD5. In particular, the 5’-end of *MT-CO1* shares partial sequence and structural similarities with the *ND5-CYB* junction (13). However, *MT-CO1* is not cleaved directly upstream of the AUG start codon, but instead a three-nucleotide 5′-UTR remains on the mature *MT-CO1* transcript. It is not known why *MT-CO1* carries this very short 5’-UTR (46). A start codon variant m.5906G>A (changing AUG to AUA) has been reported for *MT-CO1* causing MELAS/Leigh overlap syndrome (47), which is similar to the start codon variant identified in *MT-CYB* in this study. A mtDNA replication defect was proposed as disease mechanism for the *MT-CO1* start codon variant (47) but, based on the findings of our study, we would rather suspect a mitochondrial RNA processing defect similar to the *MT-CYB* start codon variant. This is also supported by the study of Antonicka et al. which showed a start codon change in *MT-CO1 (AUG>AUA)* reduced in vitro cleavage efficiency of the non-canonical junction by FASTKD5 (13). Similarly to the *MT-CYB* processing defect, a 5’-processing defect of *MT-CO1* results in a loss of *MT-CO1* translation (13,42). At the *MT-ATP8/ATP6-MT-CO3* non-canonical processing site, a microdeletion directly upstream of the *MT-CO3* start codon has been reported to affect mitochondrial RNA maturation in two patients (48,49). Although the microdeletion is located adjacent to the non-canonical processing site, the two studies reached conflicting conclusions regarding its impact on cleavage, with one reporting impaired cleavage and the other finding only a minimal effect on cleavage activity (48–50). Interestingly, *MT-CO3* can be translated from an unprocessed, tricistronic transcript. Therefore, impaired cleavage of *MT-CO3* does not affect its translation (13,42). Additional studies will be necessary to fully understand the variability between processing of the three heavy-strand non-canonical junctions and the consequences of sequence alterations. The ability of nanopore long-read direct RNA sequencing to sequence full-length native RNA will accelerate and simplify the detection of similar RNA processing defects in the future.

The single nucleotide start codon variant in the patient arose *de novo,* and we suspect the variant originated early during embryonic development. *De novo* variants in mtDNA are a common cause of mitochondrial disease, and segregation of a *de novo* variant in the germline is random (51). This can lead to mitochondrial heteroplasmy, in which two or more genetically distinct mtDNA populations coexist within a single cell. The ratio between wild-type and mutant mtDNA can vary largely between tissues or even cells, leading to a mosaic pattern (52,53). In the patient, we observed varying heteroplasmy levels and mosaicism of the start codon variant m.14749G>A. Biochemical defects typically manifest only once a critical variant threshold is exceeded (52). Consistent with this, the patient’s muscle tissue showed both high variant load and a severe complex III deficiency. A similar situation was observed in fibroblasts, which showed mosaicism for complex III activity and high m.14749G>A variant levels correlated with complex III deficiency. In blood, variant levels were low, either from early development onward or subject to negative selection (54,55). In fibroblasts with higher passage number, we observed a reduction of the variant level, which indicates that the cell population carrying the variant m.14749G>A has a growth disadvantage due to the oxidative phosphorylation defect. Segregation of the variant in the brain and nervous system is unknown, but the lack of any non-muscular involvement suggests low variant levels or a complete absence of the variant.

To conclude, we showed that a mitochondrial single nucleotide start codon variant (m.14749G>A) in *MT-CYB* causes human mitochondrial disease. Mechanistically, the mtDNA variant led to a mitochondrial RNA processing defect and revealed the importance of sequence fidelity for non-canonical processing.

## SUPPLEMENTARY DATA

Supplementary data is available.

### Supplementary data

## CONFLICT OF INTEREST

The authors declare that they have no conflict of interest.

## AUTHOR CONTRIBUTIONS

Laura Ebner: Conceptualization, Investigation, Formal analysis, Visualization, Writing – original draft, Writing – review & editing. René G. Feichtinger: Conceptualization, Investigation, Formal analysis, Visualization, Writing – original draft, Writing – review & editing. Willem E. Corver: Investigation, Visualization, Writing – original draft, Writing – review & editing. Karin Brugger: Investigation. Kathrin Zwifl: Investigation. Katja Steinbrücker: Writing – review & editing. Dietmar Schiller: Writing – review & editing. Dominik Westphal: Writing – review & editing. Daniel Weghuber: Writing – review & editing. Saskia B. Wortmann: Conceptualization, Resources, Investigation, Supervision, Writing – review & editing. Johannes A. Mayr: Conceptualization, Resources, Funding Acquisition, Supervision, Writing – review & editing.

## FUNDING

This work was supported by European Joint Programme on Rare Diseases, project GENOMIT I6478-B financed by the Austrian Science Fund FWF to J.A.M., the project Rare Diseases in Pediatrics supported by the Paracelsus Medical University (PMU) and the Salzburger Landeskliniken University Hospital (SALK) to J.A.M., and the *Verein Zukunftszehner* via the young.hope Research Centre for Paediatric and Adolescent Medicine of the SALK.

## ACKNOWLEDGEMENTS

Authors of this publication are members of the European Reference Network for Rare Hereditary Metabolic Disorders (MetabERN) - Project ID No 739543.

## DATA AVAILABILITY

The data underlying this article cannot be shared publicly due to the privacy of the individual that participated in the study. The data will be shared on reasonable request to the corresponding author.

## Supplementary data

**Supplementary table S1:** Functional analysis of mitochondrial energy metabolism in muscle. Enzyme activity measurements of mitochondrial complexes I-V.

| ***I. Enzyme investigations*** |  |  |
|---|---|---|
| Protein-related activities [mUnit/mg protein] | Patient | Controls |
| Citrate synthase (CS) | **314** | 150 - 338 |
| Complex I | **14** | 28 - 76 |
| Complex I+III | **20** | 49 - 218 |
| Complex II | **76** | 33 - 102 |
| Complex II+III | **20** | 65 - 180 |
| Complex III | **29** | 304 - 896 |
| Cytochrome c oxidase | **314** | 181 - 593 |
| Complex V | **606** | 86 - 257 |
| Citrate synthase related activities [mUnit/mUnit CS] | Patient | Controls |
| Complex I/CS | **0.05** | 0.14 - 0.35 |
| Complex I+III/CS | **0.06** | 0.24 - 0.81 |
| Complex II/CS | **0.24** | 0.18 - 0.41 |
| Complex II+III/CS | **0.06** | 0.3 - 0.67 |
| Complex III/CS | **0.09** | 1.45 - 3.76 |
| Cytochrome c oxidase/CS | **1.00** | 0.91 - 2.24 |
| Complex V/CS | **1.93** | 0.42 - 1.26 |

**Supplementary table S2:** Functional analysis of mitochondrial energy metabolism in muscle. Substrate oxidation rates.

| ***II. Substrate oxidation rates*** |  |  |
|---|---|---|
| Protein-related activities [nmol/h/mg protein] | Patient | Controls |
| [1-14C]Pyruvate+malate | **110** | 263 - 900 |
| [1-14C]Pyruvate+carnitine | **247** | 302 - 856 |
| [1-14C]Pyruvate+malate-ADP | **79** | 32 - 102 |
| [1-14C]Pyruvate+malate+CCCP | **174** | 304 - 889 |
| [1-14C]Pyruvate+malate+atractyloside | **66** | 19 - 90 |
| [U-14C]Malate+pyruvate+malonate | **141** | 282 - 874 |
| [U-14C]Malate+acetylcarnitine+malonate | **157** | 273 - 678 |
| [U-14C]Malate+acetylcarnitine+arsenite | **150** | 156 - 378 |
| [U-14C]Glutamate+acetylcarnitine | **112** | 86 - 209 |
| Citrate synthase related activities [nmol/h/mUnit CS] | Patient | Controls |
| [1-14C]Pyruvate+malate/CS | **0.35** | 1.54 - 3.55 |
| [1-14C]Pyruvate+carnitine/CS | **0.79** | 1.65 - 3.66 |
| [1-14C]Pyruvate+malate-ADP/CS | **0.25** | 0.21 - 0.41 |
| [1-14C]Pyruvate+malate+CCCP/CS | **0.55** | 1.31 - 3.11 |
| [1-14C]Pyruvate+malate+atractyloside/CS | **0.21** | 0.16 - 0.55 |
| [U-14C]Malate+pyruvate+malonate/CS | **0.45** | 1.56 - 3.87 |
| [U-14C]Malate+acetylcarnitine+malonate/CS | **0.50** | 1.16 - 2.82 |
| [U-14C]Malate+acetylcarnitine+arsenite/CS | **0.48** | 0.57 - 1.52 |
| [U-14C]Glutamate+acetylcarnitine/CS | **0.36** | 0.35 - 1.06 |

**Supplementary table S3:**
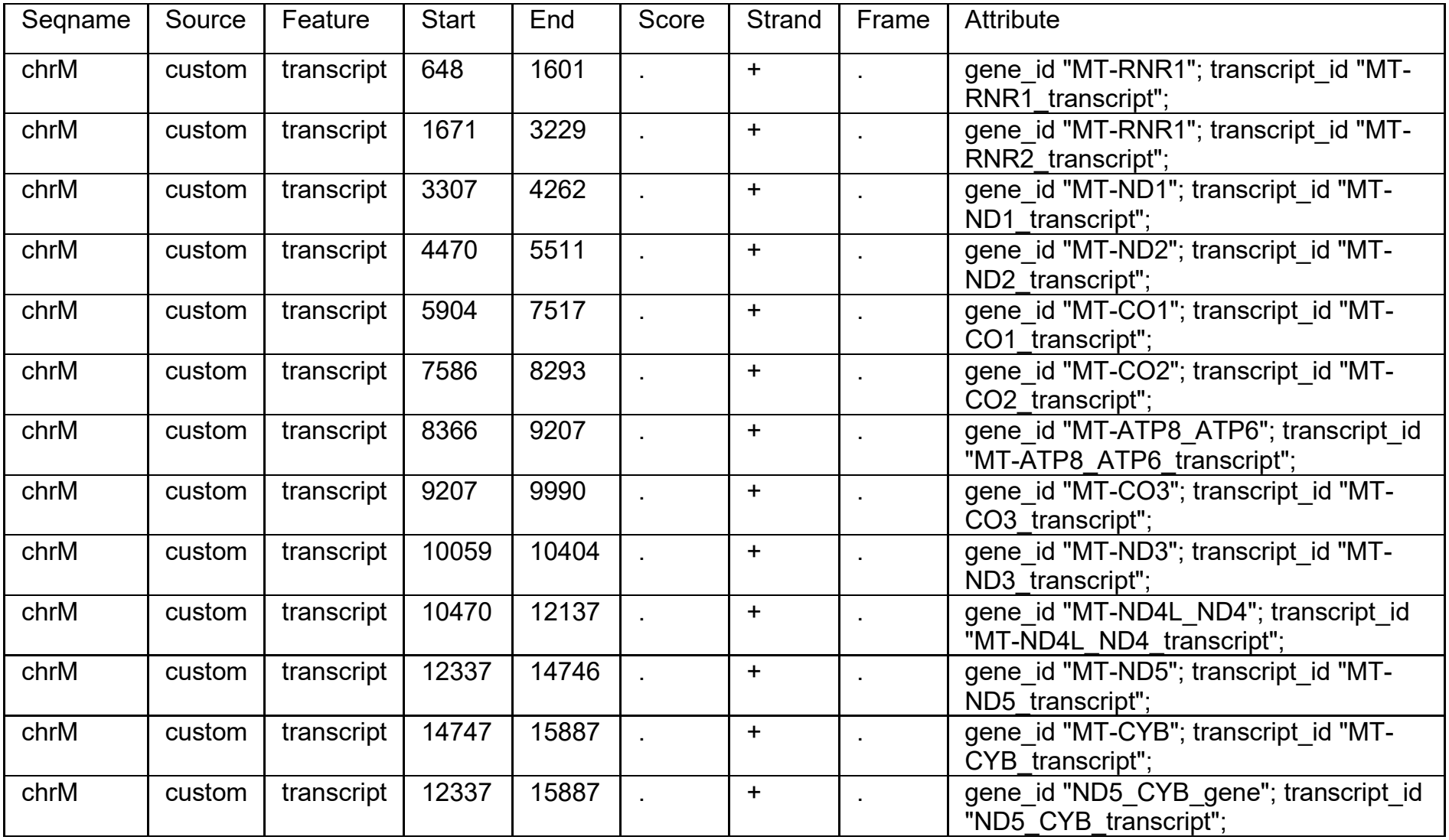
Custom GTF annotation table for the human mitochondrial genome. Custom GTF (gene transfer format) coordinates for mitochondrial genes used for quantification and differential expression analysis. Column fields follow standard GTF specifications, with specific transcript and gene identifiers detailed in the attribute column.

**Supplementary table S4:** Differential expression analysis of mitochondrial transcripts (nanopore direct RNA sequencing) using Oarfish and DESeq2. Patient: n = 1, controls: n = 9; baseMean: mean of normalized counts for all samples; log2FoldChange: log2 fold change; lfcSE: standard error; stat: Wald statistic; pvalue: Wald test p-value; padj: Benjamini-Hochberg adjusted p-values.

| Transcript_ID | baseMean | log2FoldChange | lfcSE | stat | pvalue | padj |
|---|---|---|---|---|---|---|
| MT-ATP8_ATP6_transcript | 19662.23 | -0.002 | 0.250 | -0.009 | 0.993 | 0.993 |
| MT-CO1_transcript | 37135.22 | -0.120 | 0.249 | -0.481 | 0.631 | 0.820 |
| MT-CO2_transcript | 32125.58 | 0.309 | 0.314 | 0.985 | 0.325 | 0.641 |
| MT-CO3_transcript | 19355.72 | -0.124 | 0.248 | -0.498 | 0.618 | 0.820 |
| MT-CYB_transcript | 13552.13 | -0.274 | 0.216 | -1.266 | 0.205 | 0.641 |
| MT-ND1_transcript | 8418.23 | 0.053 | 0.248 | 0.215 | 0.830 | 0.959 |
| MT-ND2_transcript | 8803.61 | 0.336 | 0.250 | 1.347 | 0.178 | 0.641 |
| MT-ND3_transcript | 15189.94 | -0.551 | 0.584 | -0.944 | 0.345 | 0.641 |
| MT-ND4L_ND4_transcript | 16962.14 | 0.029 | 0.199 | 0.145 | 0.885 | 0.959 |
| MT-ND5_transcript | 5797.48 | -0.502 | 0.283 | -1.772 | 0.076 | 0.497 |
| MT-RNR1_transcript | 3797.58 | 0.431 | 0.425 | 1.014 | 0.311 | 0.641 |
| MT-RNR2_transcript | 31099.52 | 0.218 | 0.274 | 0.794 | 0.427 | 0.694 |
| MT-ND5_CYB_transcript | 290.01 | 2.278 | 0.815 | 2.796 | 0.005 | 0.067 |

**Supplementary table S5:** Normalized counts of mitochondrial transcripts obtained from nanopore direct RNA sequencing data using Oarfish and DESeq2. Patient: n = 1, controls: n = 9.

| Transcript_ID | Counts (Patient) | Counts (mean of controls) |
|---|---|---|
| MT-ATP8_ATP6_transcript | 19634 | 19665 |
| MT-CO1_transcript | 34454 | 37433 |
| MT-CO2_transcript | 38877 | 31375 |
| MT-CO3_transcript | 17913 | 19516 |
| MT-CYB_transcript | 11406 | 13791 |
| MT-ND1_transcript | 8703 | 8387 |
| MT-ND2_transcript | 10828 | 8579 |
| MT-ND3_transcript | 10710 | 15688 |
| MT-ND4L_ND4_transcript | 17269 | 16928 |
| MT-ND5_transcript | 4218 | 5973 |
| MT-RNR1_transcript | 4948 | 3670 |
| MT-RNR2_transcript | 35591 | 30600 |
| MT-ND5_CYB_transcript | 1015 | 209 |

## Notes

### Competing Interest Statement

The authors have declared no competing interest.

